# Bacterial virulence complex formation and surface presentation is mediated through novel inter-domain FN3-like structures

**DOI:** 10.64898/2026.12.18.775110

**Authors:** CA Seers, N Slakeski, L. Zhang, M-A Sani, MA Gorman, R Smith, JE Heath, PD Veith, SM Cleal, Y Tan, MW Parker, EC Reynolds

**Affiliations:** Oral Health CRC and Melbourne Dental School, The University of Melbourne, Vic Australia; Bio21 Molecular Science and Biotechnology Institute, University of Melbourne, Melbourne, VIC 3010, Australia; Structural Biology Laboratory and ACRF Rational Drug Discovery Centre, St Vincent’s Institute of Medical Research, Fitzroy, Victoria 3065, Australia

**Keywords:** *Porphyromonas gingivalis*, Cleaved gingipain proteinase and adhesin complexes, Interdomain Fibronectin III formation, Cell surface presentation

## Abstract

*Porphyromonas gingivalis* is associated with periodontitis and related systemic morbidities including rheumatoid arthritis and Alzheimer’s disease. The gingipain proteinase-adhesin complexes comprising RgpA, Kgp and HagA are major cell surface virulence factors of the pathogen. The precursor polyproteins, containing protease catalytic (RgpA_cat_ and Kgp_cat_), cleaved adhesin (CAD) and DUF2436 domains are proteolytically processed yet remain non-covalently associated on the cell surface by an unknown mechanism. Repeated interdomain motifs designated ABM1 and ABM2 were identified. Using Kgp as the model we have examined these ABM motifs for function in complex formation and integrity. Deletions and mutations of even a single ABM residue disrupted the Kgp complex and indicated ABM1 and ABM2 as cognate binding partners. Recombinant ABM1 and ABM2 co-produced in *Escherichia coli* co-purified as a stable complex (Apair) confirming the binding association. Solution phase NMR of Apair and the crystal structure of Kgp-derived ABM1-DUF2436-ABM2 revealed ABM1 and ABM2 bind to produce a novel β-sandwich topological fold hybrid, with key characteristics of fibronectin type 3 folds. ABM1/2 hybrid cognate binding explains not only why the RgpA, Kgp and HagA complexes remain intact at the cell surface post proteolytic processing but also explains the robust character of this complex in virulence.

## INTRODUCTION

Correct presentation of adhesins and functionally active domains on the surface of a bacterium is important for effective host colonization and virulence.

*Porphyromonas gingivalis*, a keystone pathogen of periodontitis relies on cysteine proteinase-adhesins complexes of Arg-gingipain (RgpA) and Lys-gingipain (Kgp) as pivotal cell surface virulence factors for microbiome dysbiosis, host defence dysregulation and disease progression ^1–4^. The gingipains are produced as >170 kDa precursors having N-terminal catalytic domains followed by adhesin domains ^5,6^. The ∼220 kDa *P. gingivalis* haemagglutinin HagA is an adhesin of similar sequence to the RgpA and Kgp adhesins however it lacks a proteinase domain ^7^. As well as functioning to cleave environmental proteins the gingipains, especially RgpA/B, function in the maturation of other *P. gingivalis* surface proteins ^8,9^. Importantly, as part of maturation RgpA and Kgp cleave each other and also cleave HagA ^10^, yet the resulting sub-fragments remain in tight, non-covalently associated complexes. ^6,11,12^.

Examination of purified gingipain complexes and 2D-PAGE-mass spectrometry of *P. gingivalis* outer membrane extracts defined cleaved Kgp as the catalytic domain (Kgp_cat_) and 5 adhesin-like domain fragments, Kgp_A1_-Kgp_A5_ (Fig. 1a) ^2,10^. Similarly, cleaved RgpA produces RgpA_cat_, plus RgpA_A1_-RgpA_A4_, whereas HagA products are HagA_A1_-HagA_A5_, plus HagA_A1_* plus HagA_A1_**-which are repeats of HagA_A1_ ^2,10^. Not identified using 2D-PAGE were small peptides that the translated gene products indicated occurred between the cleavage points ^6,11,13^. The structures of recombinant proteins designed based upon regions of Kgp defined by the Pfam database as <u>C</u>leaved_<u>A</u>dhesin Family PF07675 <u>D</u>omains (CAD) and named K1, K2 and K3 (Fig. 1a), revealed topologically similar β-sandwich ‘jelly roll’ folds ^14–16^. Notably, the cleaved adhesin fragments and the CAD domain boundaries do not align, indicating that the Kgp maturation proteolysis can be intradomain (Fig. 1a). Purified Kgp was shown to cleave recombinant K2 at two sites within loop 8 ^14^, which are identical processing sites to that of Kgp_A2_ and Kgp_A3_ C- and N-termini respectively ^10^ (Fig. 1a). The K2 peptides remained associated post loop 8 cleavage ^14^ indicating tertiary structure is maintained. In parallel, other Kgp fragment cleavages ^10^ would correlate with loops within K1 and K3 CADs. Retention of structural integrity by K1, K2 and K3 post proteolysis resolves some but not all the apparent contradictions between the experimentally determined adhesin cleavages and the determined CAD structures.

**Figure 1.**
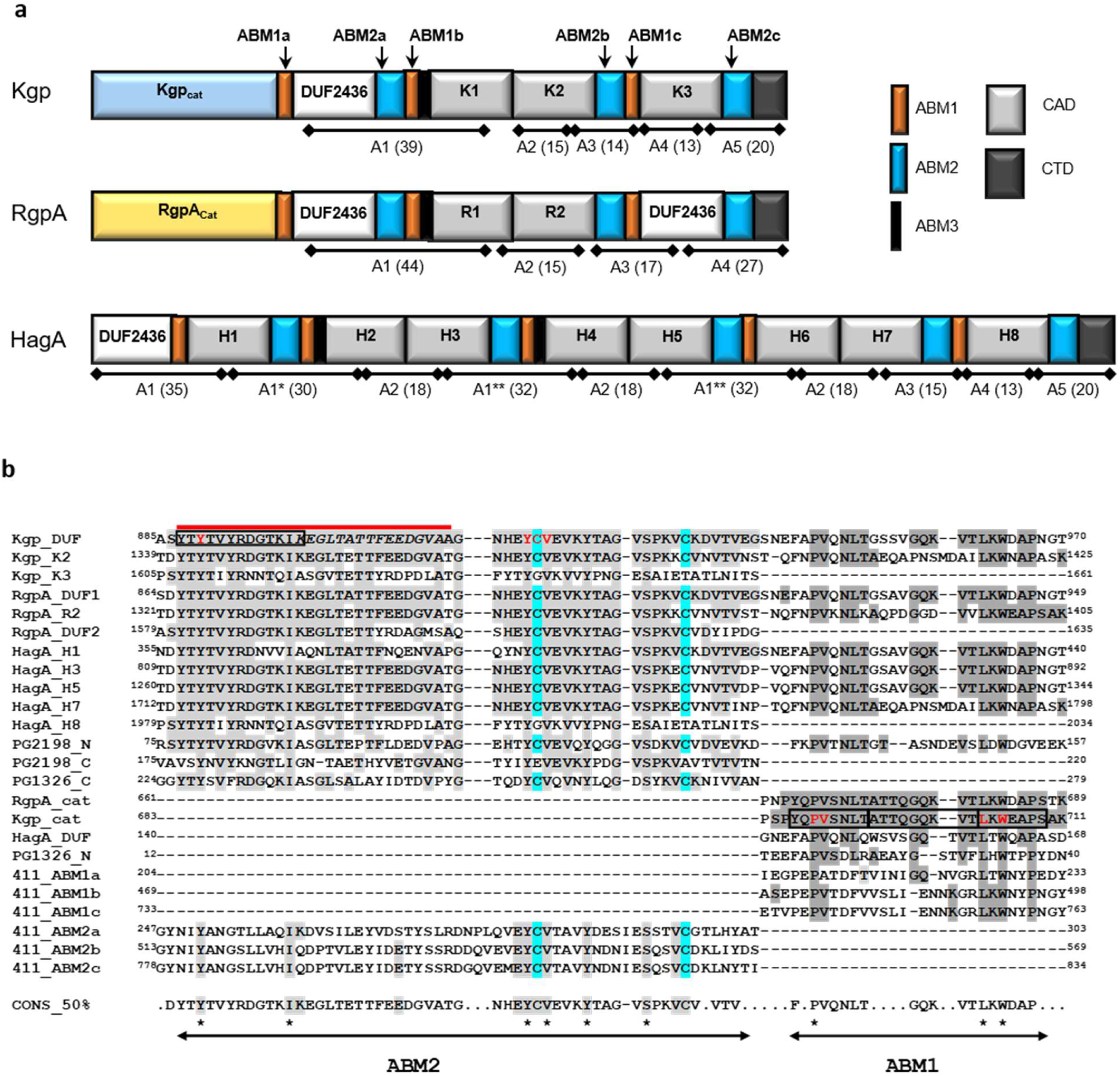
The domains of Kgp, RgpA and HagA. **a.** Schematic of the structured domains and cleaved fragments of RgpA, Kgp and HagA. The schematic omits N-term leader peptides and propeptides. The Arg- and Lys-cleaved domains A1-A5 with measured or estimated kDa mass (in brackets) are indicated. CAD, cleaved adhesin domain; CTD, C-terminal domain, type IX secretion system signal domain 52. K1, K2, K3 and DUF2436, are domains with determined 3D structures 14-16,18. ABM1 motifs are shaded in orange and ABM2 motifs are shaded in cyan. ABM3 PA repeat sites are indicated in black. **b**. Alignment of ABM2 and ABM1 sequences of *P. gingivalis* showing the extended ABM2 sequences. ABM motifs in RgpA, Kgp and HagA are noted according to the catalytic, CAD, or DUF2426 domain that they follow. PG1326 and PG2198 motifs are denoted by their occurrence in the N- or C-terminus of the protein. PG0411 ABM1 and ABM2 are denoted by the CAD that they follow. ABM2 residues are shaded based on the sequence identity with the Kgp ABM2a motif that follows the Kgp DUF2436 domain (Kgp_DUF). The extent of the originally defined ABM2 motif is indicated by the red bar above the alignment. ABM1 residues are shaded based upon identity with the Kgp ABM1a sequence that follows the Kgp catalytic domain (Kgp_cat). Kgp ABM1a and ABM2a residues deleted or scrambled in this study are in boxes. Residues that were mutated to alanine during this study (see main text) are indicated in red text. The >50% consensus sequence is written below the alignment and residues with 100% conservation are denoted with asterisks. The well conserved Cys are highlighted in cyan. The approximate boundaries of ABM2 and ABM1 are also indicted by arrows beneath the alignment.

An additional domain in the Kgp adhesin, preceding the CADs, is DUF2436. The Kgp domain structure can be extrapolated to RgpA and HagA indicating that these proteins also contain multiple CADs and DUF2436 domains ^17^. The structure of the C-term DUF2436 from RgpA was recently determined revealing a novel fold ^18^, indicating that similar to CAD, the DUF2436 fold incorporates residues known to be subject to proteolysis ^10,11^. However, inspection of the known proteolytic cleavages also shows fragmentation between the structured domains. How these fragmented, structured domains remain in association is yet to be resolved.

Additional features of RgpA, Kgp and HagA are repeats of a motif, the adhesin binding motif, ABM ^5^, now called ABM1, speculated to be involved in binding the processed RgpA catalytic domain to the RgpA adhesin. A second identified repeat, ABM2, was proposed to be involved in adhesion to host proteins. Peptide-specific antibodies directed to the ABM2 sequence EGLATATTFEEDGVA protected against periodontal bone loss and inhibited binding of the RgpA-Kgp complex to fibrinogen, fibronectin, and collagen type V ^19^. ABM1 and ABM2 flank DUF2436 and CAD domains, occurring orphan or in tandem ^17,19^ (Fig.1a). Deletion of the ABM1 at the C-terminus of the Kgp catalytic domain (Kgp_cat_) ^20^ and six histidine (Hisx6) insertions or replacements ^21^ resulted in release of Kgp_cat_ from the cell supporting the hypothesis that ABM1 is an intramolecular binding motif. However, the ABM1 binding target, or which ABM1 residues are most important for ABM1 function, has not been determined. In this study we further investigated ABM1 and the potential relationship between ABM1 and ABM2. Utilising Kgp as the model protein and *in silico* analysis combined with *in vivo* targeted deletions and mutations, we redefined ABM2 and demonstrate ABM1 and ABM2 as cognate binding partners. Recombinant peptide characterisations reveal hyperstable ABM1-ABM2 interaction. Nuclear magnetic resonance (NMR) and X-ray crystallography structural studies reveal that non-contiguous ABM1 and ABM2 cognate domains combine to form a novel, hybrid structure with topology reminiscent of fibronectin type III (Fn3) domains. We propose that this novel ABM1-ABM2 hybrid structure enables retention of the cleaved Kgp, RgpA and HagA polyproteins as complexes on the surface of *P. gingivalis* with functional domains presented to maximise virulence.

## Results

### Defining the ABM1 and ABM2 structural boundaries

To improve our understanding of ABM1 and ABM2 in *P. gingivalis* the Kgp ABM sequences were used in BLASTP searches of the translated *P. gingivalis* W83 genome ^13^. In addition to the gingipains and HagA, *P. gingivalis* proteins identified with ABM1 and ABM2 are PG1326, PG2198 and PG0411, the latter of which also has 3 CAD modules. Apart from PG2198, there are equal numbers of ABM1 and ABM2 in each protein, five of each in HagA, three of each in RgpA, Kgp and PG0411 and one of each in PG1326. According to the translated nucleotide sequence ^13^ the N-terminus of PG1326 lacks a typical type I signal peptide thus it may be that *PG1326* is a truncated adhesin coding gene. ABM1 and ABM2 are orphan at the N- or C-terminus of the adhesin region respectively, otherwise they occur closely in tandem as contiguous ABM2-ABM1, or in the case of PG0411 as ABM1-ABM2 pairs separated by 13-14 residues (Fig. 1b). A PN-repeat motif, ABM3, which has function in binding host proteins ^19^ follows several, but not all ABM2-ABM1 pairs of Kgp, RgpA and HagA. Based upon stoichiometry it holds that ABM2 is potentially the ABM1 cognate binding target. Notably, the amino acid sequence alignment of all these proteins indicates the ABM2 motif is 26-28 residues longer than originally defined ^19^, with well conserved and fully conserved residues, including pairs of cysteine residues (Fig. 1b).

### Kgp ABM1a and ABM2a are not tolerant to sequence changes

To further analyse ABM1a we used modification of the SOE-PCR and fragment exchange protocol described in Huq *et a*l (2013) ^20^ (see Materials and Methods below, **Tables S1, S2**) to delete codons for Kgp residues within the ABM1a N-terminus Y686-T693 (Del_N) and the C-terminus, L703- S709 (Del_C). To examine the effect on Kgpcat cell retention, the vesicle-free culture supernatant (VFSN) of each mutant was analysed by denaturing SDS-PAGE and compared to the *P. gingivalis* Kgp positive control strain ECR368 (Kgp-pos) and Kgp-negative control ECR364 (Kgp-neg1) ^20^. As previously observed ^20^, when the complete ABM1a was deleted Kgpcat was found as the prodomain precursor (ProKgpcat) in the culture fluid that was processed over time in 2 steps, to give after 1 day of incubation (day 1) Kgpcat with a partial prodomain (58 kDa) then finally mature and active Kgpcat (48 kDa) (day 3). Similarly, after day 1 the VFSN of partial ABM1a deletants produced major protein bands at approximately 69 and 58 kDa that were absent in the controls, consistent with ProKgpcat and truncated ProKgpcat (Fig. 2a). Western blot using polyclonal anti-Kgp propeptide antibodies confirmed that these bands were Kgp with propeptide sequences (Fig. 2b). By day 3 these bands mostly disappeared and instead a major band of 48 kDa consistent with Kgpcat appeared (Fig. 2a). Lys-specific proteolytic activities of the full ABM1a deletant (ABM1d), Del_N and Del_C mutant VFSN were significantly increased compared to Kgp-pos (p<0.05) whereas the mutant whole cell Lys-specific proteolytic activities were significantly reduced relative to Kgp-pos (*p* < 0.005) confirming Kgpcat was in the culture fluid of the ABM1 deletants with disrupted cell association (Fig. 2c,d).

**Figure 2.**
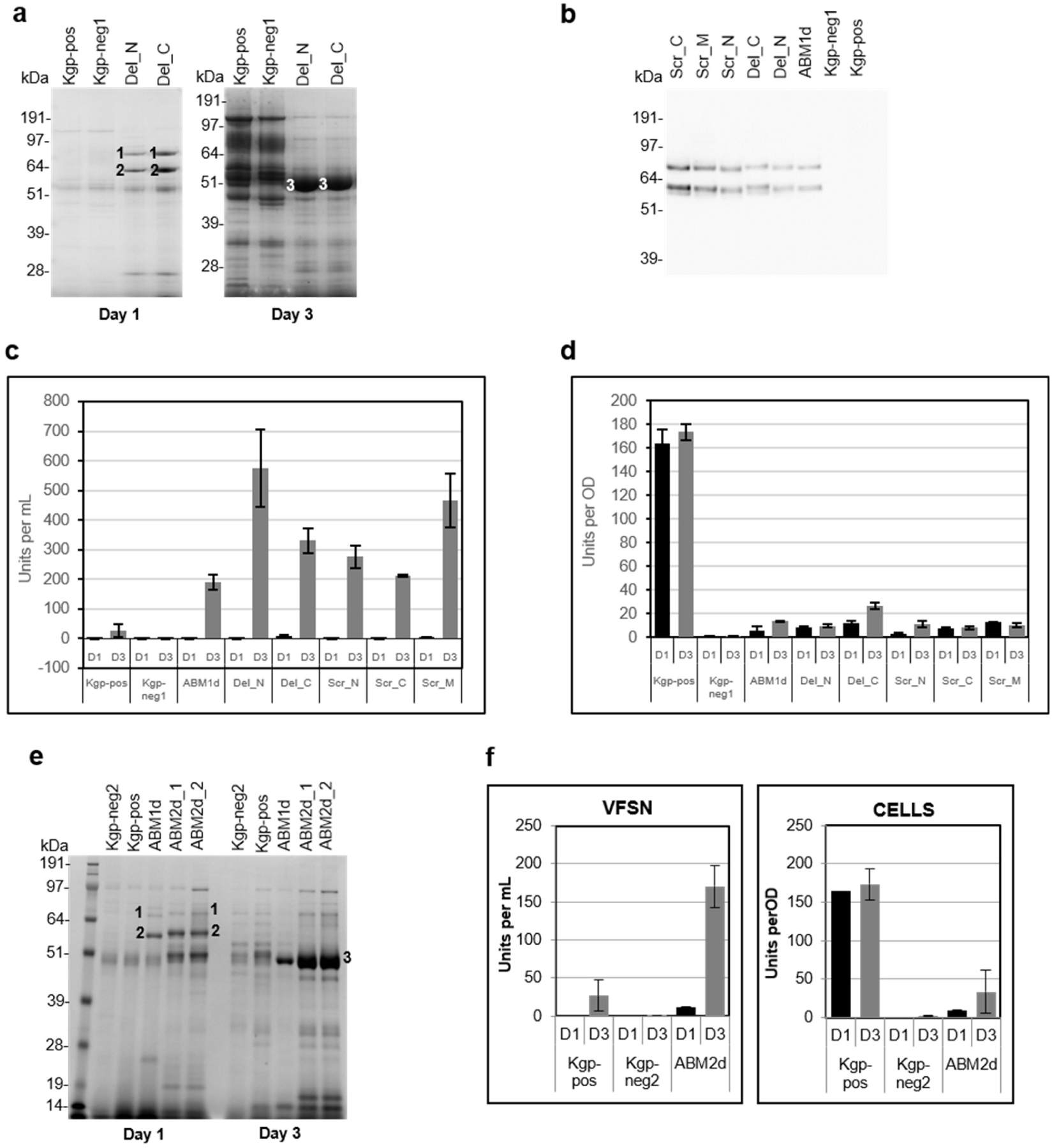
The effect of modification of Kgp ABM1a and ABM2a on Kgp_cat_. **a.** SDS-PAGE gel of VFSN. ProKgp_cat_ (bands 1), half-ProKgp_cat_ (bands 2), mature Kgp_cat_ (bands 3). **b.** Western immunoassay using rabbit anti Kgp-propeptide polyclonal antibodies to probe day 1 VFSN. **c, d**. Lys-specific activities in VFSN (**c**) and whole cells (**d**) of *P. gingivalis* ABM1a deletion and sequence scrambled strains and Kgp-pos and Kgp-neg1 controls. **e.** SDS-PAGE gel image of VFSN from Kgp-pos and Kgp-neg2 controls, the ABM1a deletant and two ABM2d deletant replicant clones are ABM2d_1 and ABM2d_2. Bands 1, Pro-Kgp_cat_, bands 2, partially processed Kgp_cat_, bands 3 mature Kgp_cat_. **f.** VFSN (left panel) and whole cells (right panel) Lys-specific activity of ABM2d mutant and controls. ABM1a deletion mutants are ABM1d, Del_N and Del_C. ABM1a, sequence scrambled mutants are Scr_N, Scr_C, Scr_M. Kgp positive control strain Kgp-pos, Kgp-negative control strains Kgp-neg1 and Kgp-neg2. In activity assays separately grown cultures were used, n ≥ 3 each and units are production of *p*-nitroanilide from GPKNA in nmol min^-1^. Welch’s 2-tailed t-test (unequal variance) showed whole cell Kgp activity of ABM1a deletion and scrambled mutants and the ABM2d mutant at day 1 and day 3 was lower than Kgp-pos (p<0.005) and in VFSN on day 3 was higher than Kgp-pos (p < 0.05) (Table S3).

To address the possibility that deletion of each ABM1a sub-motif had a detrimental effect on the spatial relationship of a sub-motif to its potential adhesin binding partner, we also used the same protocol to make Kgp mutant proteins in which ABM1a sub-motifs were scrambled rather than deleted, reasoning that this scrambling would interrupt any linear binding epitope yet maintain the overall polarity/hydrophobicity of the sequence. We changed 686YQPVSNLT693 to 686SVLNYPTQ693 (Scr_N), 694ATTQGQKVT702 to 694TGQAVTQTK702 (Scr_M) and 703LKWEAPS709 to 703EASKPWL709 (Scr_C). Again, Kgpcat cell retention was affected, with ProKgpcat observed in the VFSN which was processed to active Kgpcat over time (Fig 2b-d, Table S3).

We then explored if deletion within the first ABM2 of Kgp, ABM2a, could affect Kgpcat retention. To enable the genetic recombination to obtain ABM2a mutations we produced an additional *kgp*-negative strain in which the *kgp* promoter and the entire Kgp coding region was replaced by the antibiotic marker gene *cepA* (Kgp-neg2). We then returned recombinant *kgp* (including the *kgp* promoter) with deletion of codons for 887YTYTVYDRGTKIK909 (ABM2d). We found that ABM2d Kgpcat was not retained on the cell and instead was released into the culture fluid, similarly to ABM1a mutants as ProKgpcat (Fig. 2e). The ProKgpcat bands of the ABM2d mutant were retarded in migration through denaturing SDS-PAGE relative to the Pro-Kgpcat produced by ABM1d due to retention of the ABM1a motif. Increased Lys-specific activity in the ABM2d VFSN and reduced cell Lys-X activity confirmed Kgpcat release from the cells (Fig. 2f), Table S3). Together these results support the contention that ABM1 and ABM2 are cognate binding partner motifs, possibly with ABM1a and ABM2a forming an interacting pair.

### The distribution of KgpA1 is affected by ABM1a and ABM2a deletions

To further investigate the effect of ABM changes on the adhesins we conducted Western immunoassays on *P. gingivalis* whole cells. The cells were disrupted using Triton X-114 before treatment with combinations of heat denaturation and reducing conditions prior to electrophoresis. Probing Kgp-pos proteins electrophoresed with or without heating or DTT using RgpAcat polyclonal antibodies ^22^, showed the typical 60-90 kDa ladder profile of the anionic lipopolysaccharide-modified Arg-specific proteinase RgpB ^23,24^. RgpB is a *P. gingivalis* arginine specific protease that has 97% identity to RgpAcat but lacks adhesins ^5^, therefore it will be bound by anti-RgpA antibodies. However, above RgpB and despite the presence of SDS, in the absence of heat high molecular mass species of >191 kDa is observed. Once heated, the complex dissociates and bands detected at ∼54kDa (with DTT) or ∼54 kDa and 48 kDa (no DTT) (Fig. 3a). Probing using monoclonal antibody mAb 1G12 raised using the peptide YRDGTKIKEGLTATTFEEDGVA, a sequence found in Kgp ABM2a as well as RgpA ABM2a (in KgpAA1 and RgpAA1, fragments), ^25^ also revealed the high molecular mass complex in unheated samples. When sample was heated only a weak signal to a band of ∼40 kDa MW was detected. With heat and DTT reduction bands at ∼ 40 and 43 kDa were observed that could be attributable to the KgpA1 (39 kDa) and RgpAA1 (44 kDa) gingipain fragments (Fig. 3a). An explanation for this weak signal in the absence of DTT is that intra- or intermolecular disulfide bond formation with the heat-only denatured protein masks the MAb 1G12 epitope, whereas this is not impeded by disulfide formation in the natively folded complex.

**Figure 3.**
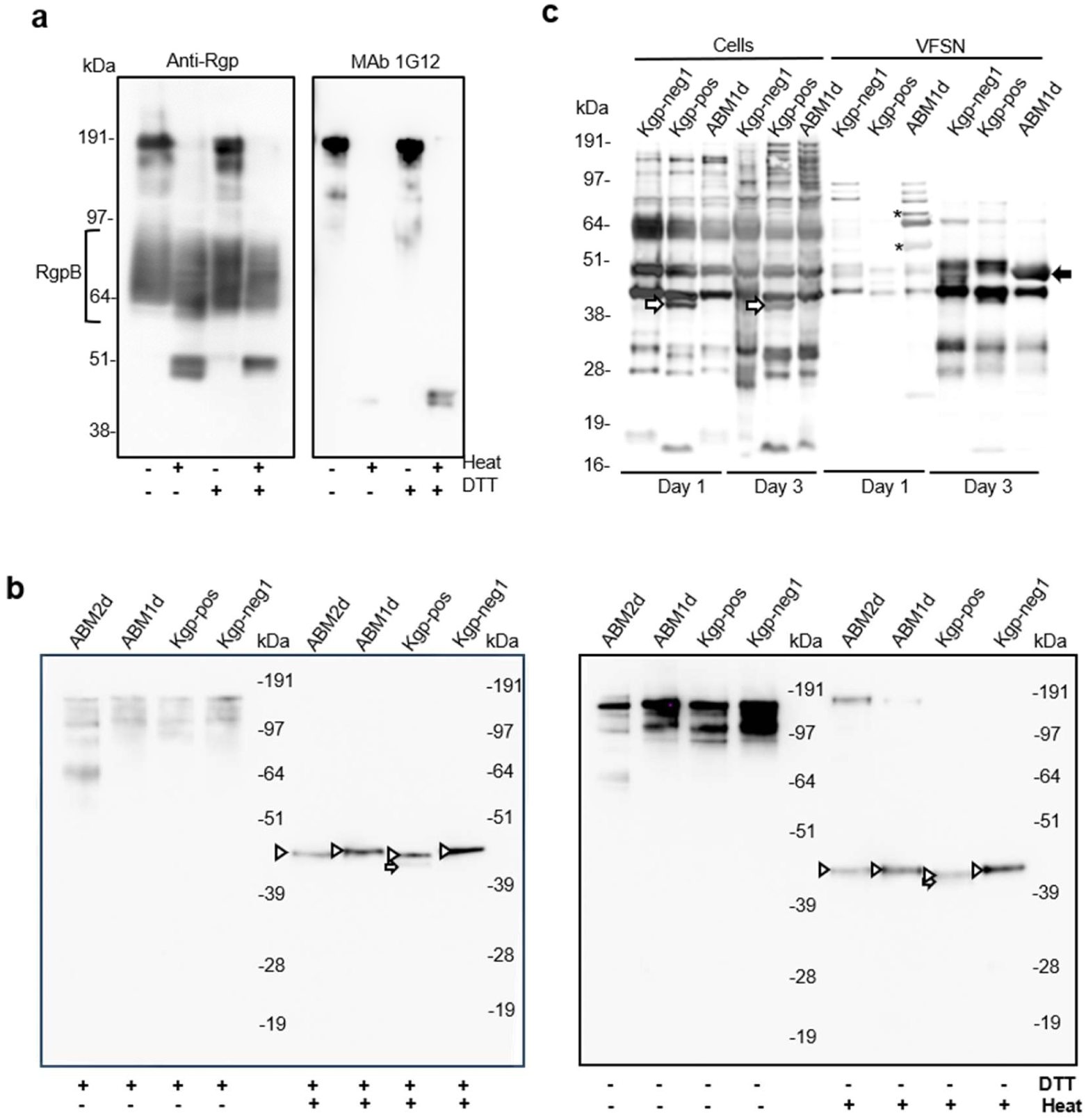
Adhesin distribution in ABM mutants as shown by western blot. **a.** Kgp-positive control (Kgp-pos) probed using anti Rgp sera (left panel) and anti-ABM2 mAb 1G12 (right panel). Kgp-pos cells treated with or without heat and DTT before electrophoresis. **b.** Kgp-negative control (Kgp-neg), Kgp-pos, ABM deletants ABM1d and ABM2d whole cells treated with or without heat and DTT before electrophoresis, using anti-ABM3 mAb 1D6 as probe. Adhesin fragments Kgp_A1_ and RgpA_A1_ are indicated by the open arrow or open triangles respectively. **c.** Kgp-neg1, Kgp-pos and ABM1d whole cells and supernatants probed with anti-complex polyclonal sera. The open arrow indicates putative Kgp_A1_, asterisks Pro-Kgp and closed arrow Kgp_cat_.

We then used monoclonal antibody MAb 1D6 that was raised to the long PN repeat ABM3 sequence found in RgpAA1 and KgpA1, PNGTPNPNPNPNPNP, ^25^ to probe for the RgpAA1 and KgpAA1 adhesin domains. In the absence of heat, with or without DTT, proteins with ABM3 epitopes of Triton X-114 lysed Kgp-neg1, Kgp-pos, ABM1d and ABM2d whole cells migrated through an SDS-PAGE gel as high molecular mass bands migrating ∼110 −125 kDa indicating the adhesins of RgpA and/or Kgp were still cell-associated in the deletants. With the application of heat two immunoreactive bands consistent with both RgpAA1 and KgpA1 could be seen in Kgp-pos extract in the presence or absence of DTT but only one band ∼ 43 kDa, likely RgpAA1 was obvious in the various Kgp mutant strains suggesting KgpA1 was not within the surface complex of the deletants. The weaker intensity of the KgpA1 band in the Kgp-pos sample is consistent with active site titration results that showed RgpA abundance in *P. gingivalis* is ∼3x that of Kgp ^26^. In Kgp-pos where cell-associated Kgp activity is present, RgpA_A1_ migrates with slightly lower molecular mass than in the Kgp mutants, which is consistent with the previously established RgpA_A1_ processing by Kgp_cat_ ^10^ (Fig. 3b).

Western immunoassay of Kgp-neg1, Kgp-pos and ABM1d cells and VFSN using anti-RgpA/Kgp/HagA-complex antibodies ^12^ gave a profile showing multiple bands, consistent with the many proteolytic fragments of the complex. The putative Kgp_A1_ band was evident in Kgp-pos but not Kgp-neg1 or ABM1d whole cells (Fig 3c, open arrow). In the ABM1d day 1 VFSN ProKgp_cat_ was evident (asterisks) and mature Kgp_cat_ at day 3 (closed arrow). Most immunoreactive bands were similar between the control strains and the ABM1a deletion strain suggesting most RgpA and HagA complex components were present. Overall, the Western blot analysis indicated that the Kgp complex is destabilised by loss of ABM1a or ABM2a.

### Mutation of single ABM residues is enough to disrupt complex formation

The sequence alignments of ABM1 and ABM2 (Fig. 1) revealed several well conserved residues. We point-mutated in Kgp several of these to alanine, ABM1a residues P688, V689, L703 and W705 and ABM2a residues Y889, Y919, C920 and V921. Each mutation affected Kgp_cat_ cell retention to some extent (Fig.4a,b). Whole cell Kgp activities of point mutants at day 1 and day 3 were lower than Kgp-pos (Welch’s t-test p < 0.005, except V689A p<0.05). In contrast, VFSN Kgp activities of point mutation strains on day 3 were significantly higher than Kgp-pos strains (p < 0.05), except V689A, which although the mean activity was higher (Fig. 4b), the calculated p-value was not significant (Table S3).

**Figure 4.**
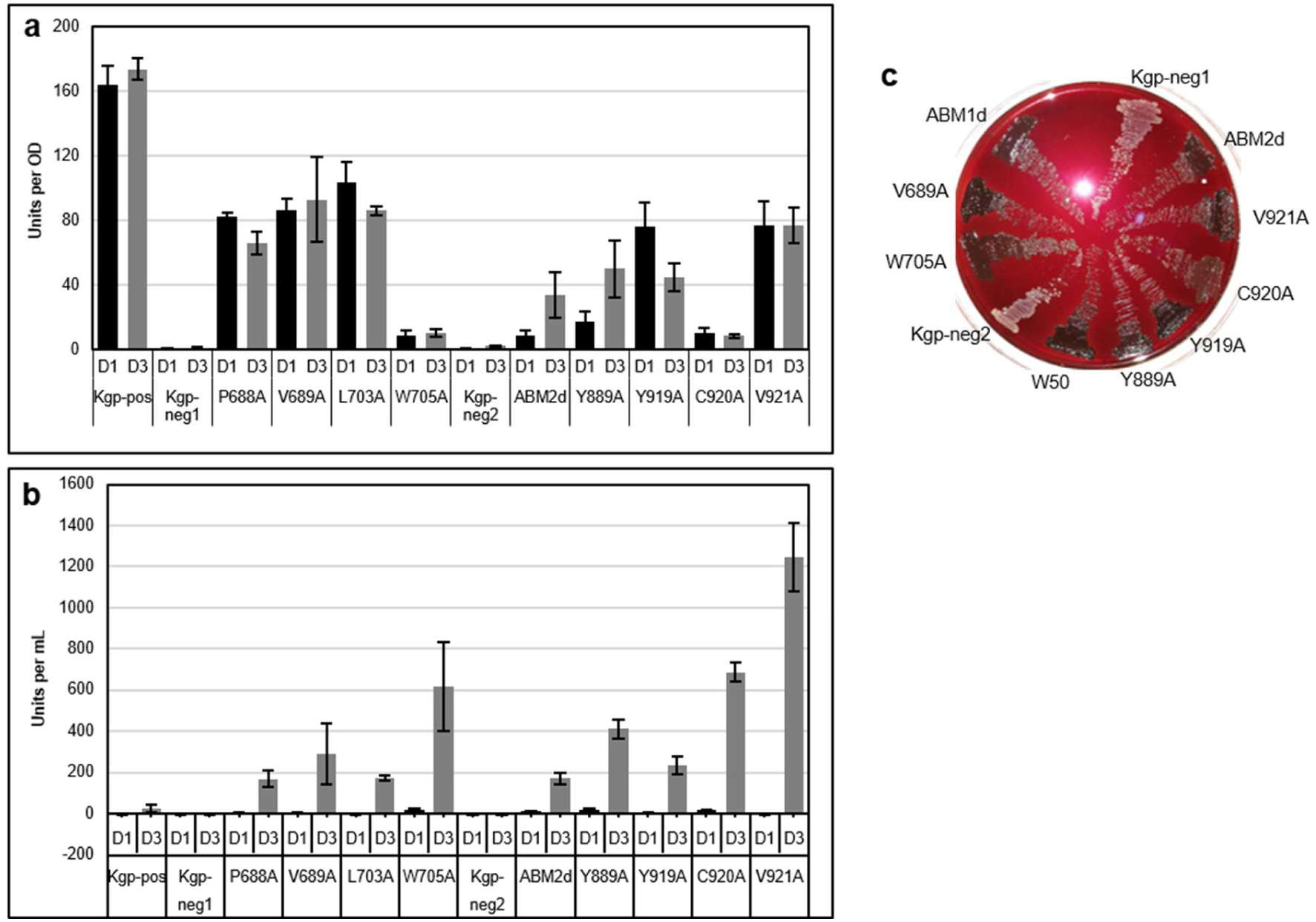
Point mutation in ABM1a and ABM2a is sufficient to destabilise the Kgp complex. **a, b.** Lys-specific activity on whole cells (**a**) and in VFSN (**b**) of ABM1a and ABM2a point mutation strains as indicated. Kgp-pos, Kgp positive control strain; Kgp-neg1 and Kgp-neg2 are Kgp negative control strains. Separately grown cultures were used, n ≥ 3 each and units are production of *p*-nitroanilide from GPKNA in nmol min^-1^. Welch’s 2-tailed t-test (unequal variance) showed whole cell Kgp activity of ABM1a and ABM2a point mutants at day 1 and day 3 was lower than Kgp-pos (p < 0.005, except V689A p<0.05) and in VFSN on day 3 was higher than Kgp-pos for all strains (p < 0.05, except V689A not significant) (Table S3). **c.** Pigmentation after 5 days of growth on HBA of *P. gingivalis* wild type (W50) and various ABM mutants.

Pigmentation of colonies of *P. gingivalis* W50 growing on agar plates containing blood progresses from beige (day 3) to brown (day 5) to glossy to black (day 7). Pigmentation is due to deposition of *µ*-oxo bishaem, a compound derived from haem extracted from haemoglobin in a process dependent on gingipains ^27^. Initial Kgp proteolysis of surface-exposed Lys residues of haemoglobin, exposes further Lys residues plus Arg residues for processing by Arg-gingipains ^28^. Thus, in the absence of Kgp haem acquisition from haemoglobin is restricted, and in turn pigmentation is affected. The impact of the various ABM mutations was evident in the altered pigmentation of the mutants on blood agar plates. The Kgp-negative control strains Kgp-neg1 and Kgp-neg2 produce no pigmentation on blood agar after 5 days of incubation in contrast to the wild-type *P. gingivalis* W50 which is dark brown at this stage. The ABM deletion and mutant strains ABM1d, ABM2d, W705A and C920A are light brown after 5 days. Reduced pigmentation is also evident for the Y889A mutant whilst other mutants are intermediate in pigmentation (Fig. 4c). The gradation in pigmentation may reflect the kinetics of release and/or activation of Pro-Kgp_cat_ released from the mutant cells but trapped within the colony, with subsequent processing of haemoglobin. The slowed pigmentation and the almost complete loss of active Kgp_cat_ on the surface of cells with Kgp W705A and C920A mutations (Fig. 4a,b) indicates that these are critical residues for integration of Kgp_cat_ into the cell surface complex.

### Co-produced recombinant cognate ABM1 and ABM2 peptides associate

To further examine the potential for ABM1 and ABM2 to be cognate binding partners we co-produced Kgp ABM1a and Kgp ABM2a in *Escherichia coli*. To do this the nucleotides coding Kgp residues G681-S709 and M877-G941 were cloned behind separate T7 promoters in pETDuet^TM^-1 (Novagen). This resulted in production of a histidine-tagged ABM1a peptide and a non-tagged ABM2a peptide (Fig. 5a, Table S4). Both co-produced peptides would only be retrieved from *E. coli* using nickel affinity if they were complexed (Apair). The peptides did co-purify in a highly soluble complex that could reach a concentration in excess of 200 mg mL^-1^(Fig. 5b). The composition of purified Apair was confirmed using liquid chromatography/electrospray ionization time of flight mass spectrometry (LC-MS) (Fig. 5c) showing over 95.1% purity on size exclusion chromatography with multi-angle static light scattering (SEC-MALS) (Fig.S1a). The determined LC-MS mass of 4597 Da was consistent with ABM1a with loss of one Met ^29,30^. Minor gluconoylation ^31^ was detected in ABM1a (4775 Da) and the mass 7054 Da was attributable to ABM2a with a loss of two protons due to the formation of a C920-C934 intramolecular disulfide bond (Fig. 5b, Table S5). Analysis using Ellman’s reagent showed no free thiols in Apair, consistent with the LC-MS result. Using SDS-PAGE Apair could only be observed to fully dissociate following reduction with DTT and heating in the presence of SDS (Fig. 5b), similar to observations for the whole cell RgpA/Kgp/HagA complexes (Fig. 3). In native-PAGE or SDS-PAGE, without heating before gel loading, Apair migrated at a mass consistent with an Apair dimer. However, sedimentation equilibrium analytical ultracentrifugation (SE-AUC) analysis estimated Apair to have a molar mass of 11,741 Da which correlates well to the theoretical 11,652.7 Da mass of a single Apair ABM1-ABM2 peptide heterodimer. Thus, Apair is a single species in native form (Fig. 5d). This result was also supported by SEC-MALS (Fig. S1a,b) and sedimentation velocity analytical ultracentrifugation analyses (SV-AUC; Fig. S1c,d), with respective estimation of Apair mass of 12.4 kDa and 12.8 kDa.

**Figure 5.**
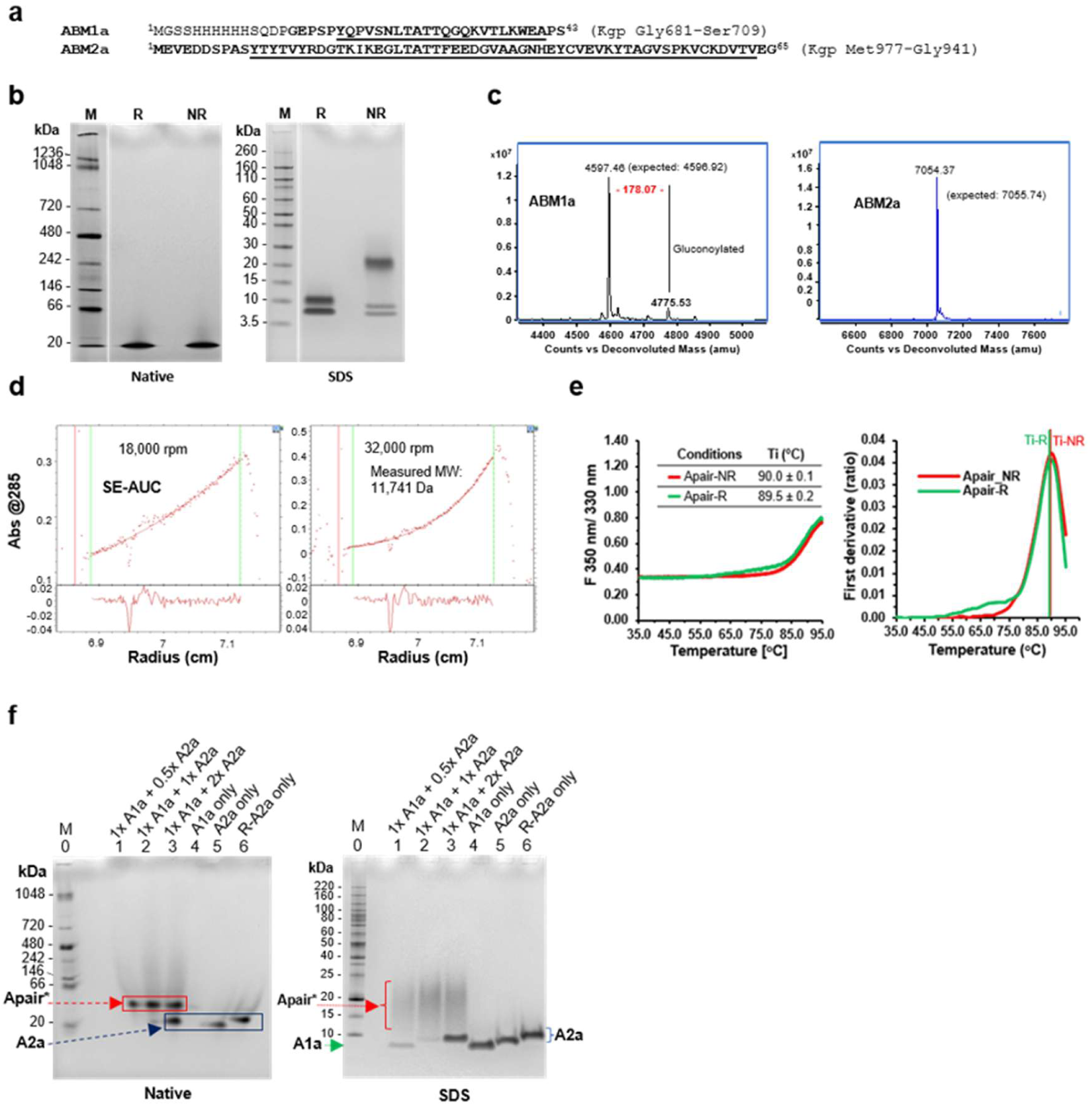
Recombinant ABM1 and ABM2 peptides copurify. **a.** Sequence of recombinant peptides co-produced in *E. coli*. The His-tagged ABM1a with flanking vector-derived residues (ABM1a is underlined, bold text) and recombinant ABM2a peptide with flanking Kgp residues (ABM2a underlined). **b**. Apair complex can be co-purified using Ni-affinity resin. Native PAGE and SDS- PAGE of Apair under reducing (R) and non-reducing (NR) conditions. M: protein standards. **c.** Mass spectrometry determined molar masses of purified Apair peptides. **d.** SE-AUC analysis of Apair with two rotor speeds on an XL-I analytical ultracentrifuge. The equilibrium distributions were fitted globally to a single species model using the program SEDPHAT. **e.** Thermal stability of Apair assessed by thermal melting experiments under reducing and non-reducing conditions on a NanoTemper Tycho NT. 6. Left: melting profiles for reduced (0.5 mM TCEP) and non-reduced Apair; Right: first derivative plots of ratio F350/F330 vs temperature. **f.** Native and SDS- PAGE analysis of Apair* under non-reducing conditions, except lane 6 which is a reduced sample of ABM2a. A1a: ABM1a; A2a: ABM2a.

Incubation of Apair in the denaturants 8M urea or 1% SDS prior to loading onto a nickel-affinity column showed no separation of the peptides as indicated by the absence of ABM2a in the flow through, demonstrating robust peptide binding and fold (Fig. S1e). Addition of 100 mM DTT plus the denaturants (8M urea and 1% SDS) enabled partial separation of the peptides (Fig. S1f,g), indicating the intra-peptide disulfide bond provides some stability to the structure. Apair was also resistant to heat under reducing conditions (Fig. S1h). Thermal stability analysis showed that Apair has a remarkably high inflection temperature of 90.0°C and when reduced 89.5 °C (Fig. 5e).

Despite extremely tight binding between ABM1a and ABM2a, dissociation of Apair was achieved via HPLC under high pressure and denaturing conditions in methanol, enabling preparation of individual ABM1a and ABM2a peptides (Fig. 5f and Fig. S1i). It was noted that in PBS at neutral pH ABM2a was soluble whereas ABM1a needed to be solubilised in acidic conditions, e.g. pH 3.5. In native-PAGE unreduced ABM2a migrated at the 20 kDa marker position but had retarded migration when the intramolecular disulfide bond was dissociated upon reduction (Fig. 5f). ABM1a essentially did not enter the native gel owing to the ABM1a pI (theoretically 6.63) being close to the pH 6.8 of the native running buffer.

When combined, the individual ABM1a and ABM2a re-associated readily to form a highly stable complex Apair*. Apair* migrated as a discrete band in native PAGE and, like Apair, was resistant to dissociation in non-reducing SDS-PAGE when the sample was heated before loading (Fig. 5f).

We then tested if ABM1a and ABM2a bind in a different context of a contiguous Kgp sequence by producing in *E. coli* the Kgp residues K676-S942 which encompass ABM1a-DUF2436-ABM2a (ADA) (Fig. 1a, Fig. 6a). Native PAGE under reducing or non-reducing conditions showed the majority of ADA migrated at a mass consistent with a dimer, whereas in denaturing SDS-PAGE ADA resolved as a monomer, with trace amount of dimer that migrated at lower mass upon reduction (Fig. S2a). Both gel shift (Fig. S2a) and LC-MS analysis (Fig. S2b) indicated the presence of an intramolecular disulfide bond in monomeric ADA, presumably within ABM2a as observed in Apair. The LC-MS also indicated ADA lacked the N-term Met residue. Analytical size exclusion chromatography also indicated that ADA was a monomer (Fig. S2c) although it ran to a dimer position in the native gel (Fig. S2a). ADA had two melting transitions with Ti 71.8 and 80.0 °C, showing it was less thermostable than Apair (Fig. S2d) but consistent with potentially two domains, DUF2436 and an ABM1-ABM2 module.

**Figure 6.**
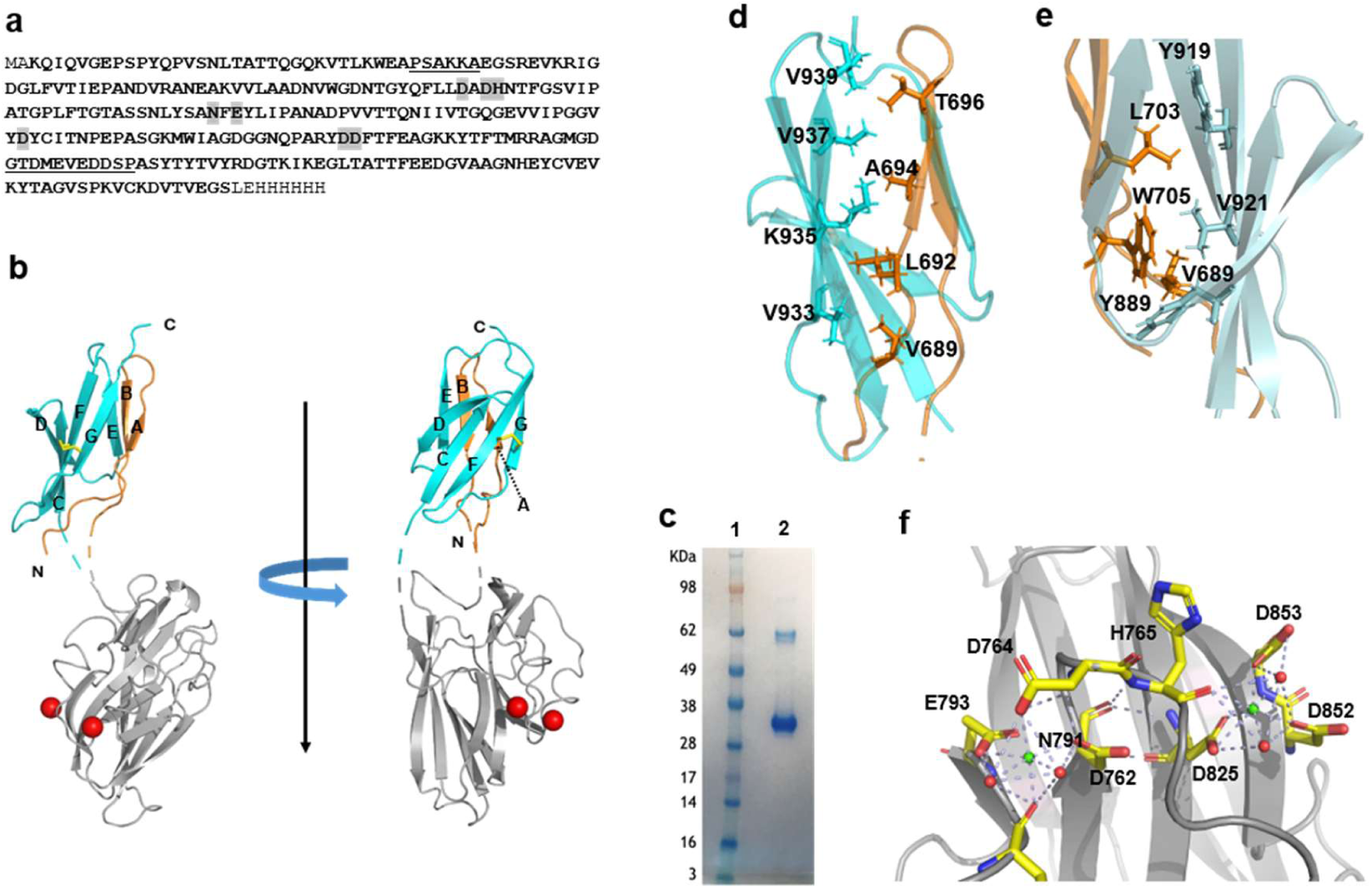
Crystal structure of ADA**. a.** Sequence of ADA including Kgp 676Lys to 942Ser. Residues not visible in electron density maps for ADA structure determination are underlined. DUF2436 residues involved in binding calcium ions, D762, D764, H765, N791, E793, D825, D852, D853 are shaded in grey. **b.** Ribbon representation of ADA, ABM1a orange, ABM2a cyan, DUF2436 grey. The disulfide bond is shown as yellow sticks. The seven-strands forming the FN3-like fold are labelled A-G. Residues linking ABM1a and DUF2436 that could not be modelled are represented by the dashed line. Two sequestered calcium ions on the DUF2436 surface are shown as red spheres. **c.** Non-reducing SDS-PAGE of washed ADA crystals showing intact ADA. Lane 1, size standard; lane 2, ADA. **d.** Side-chain zipper interaction between βA and βG. **e.** Residues within the hydrophobic core of the ABM1-ABM2 sandwich that when mutated impacted retention of Kgp_cat_ on the surface of *P. gingivalis*. **f.** Cartoon representation of the calcium binding sites of DUF2436 showing the bond coordination. Water and calcium ions are shown as red and green spheres respectively. Images were rendered using The PyMOL Molecular Graphics System, Version 3.1.6.1 Schrödinger, LLC (https://www.pymol.org/).

### ABM1 and ABM2 can combine to form a novel FN3-like fold

ADA was then crystallised and subject to X-ray crystallographic analysis with the resulting crystal structure resolved to 1.7 Å resolution (Table 1). The structure of ADA consists of two distinct, non-contiguous domains, in which the N- and C terminal ABMs adopt an immunoglobulin/FN3 fold joined to the DUF2436 domain, an arrangement consistent with the thermal melt results (Fig. 6b). Residues P708-A713and G870-P884 joining the two ADA domains were not visible in the electron density maps and thus were not modelled. To confirm that this was not due to ADA undergoing proteolytic degradation, crystals were harvested from the crystallisation drop, washed with fresh crystallisation solution to remove any remaining protein and dissolved in SDS loading buffer. The resulting SDS-PAGE gel showed the constituents of the crystals ran at the predicted size of ∼ 30 kDa consistent with the intact ADA (Fig. 6c).

**Table 1.**
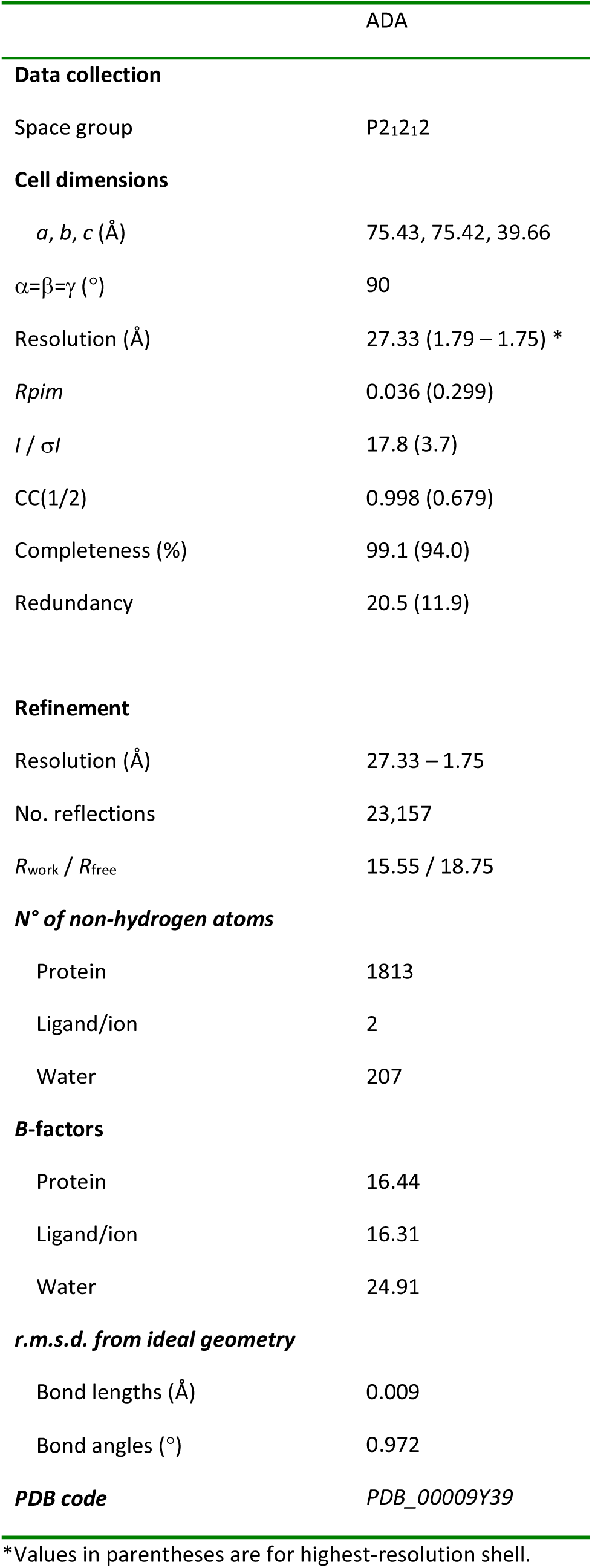
Data collection and refinement statistics.

|  | ADA |
|---|---|
| **Data collection** |  |
| Space group | P2<sub>1</sub>2<sub>1</sub>2 |
| **Cell dimensions** |  |
| *a*, *b*, *c* (Å) | 75.43, 75.42, 39.66 |
| α=β=γ (°) | 90 |
| Resolution (Å) | 27.33 (1.79 – 1.75) * |
| *Rpim* | 0.036 (0.299) |
| *I* / σ*I* | 17.8 (3.7) |
| CC(1/2) | 0.998 (0.679) |
| Completeness (%) | 99.1 (94.0) |
| Redundancy | 20.5 (11.9) |
| **Refinement** |  |
| Resolution (Å) | 27.33 – 1.75 |
| No. reflections | 23,157 |
| *R*<sub>work</sub> / *R*<sub>free</sub> | 15.55 / 18.75 |
| ***N° of non-hydrogen atoms*** |  |
| Protein | 1813 |
| Ligand/ion | 2 |
| Water | 207 |
| ***B*-factors** |  |
| Protein | 16.44 |
| Ligand/ion | 16.31 |
| Water | 24.91 |
| ***r.m.s.d. from ideal geometry*** |  |
| Bond lengths (Å) | 0.009 |
| Bond angles (°) | 0.972 |
| ***PDB code*** | *PDB_00009Y39* |

\*Values in parentheses are for highest-resolution shell.

The ABM1a+ABM2a FN3 fold is consistent with the ABM being cognate binding partners. FN3/Ig folds are typically 7-stranded antiparallel β-sandwiches with a single chain polypeptide having the topology of one sheet having β-strands A,B,E, and the other β-strands C,D,F,G. The ADA FN3 fold is unusual, being formed by non-contiguous peptide chains. In ADA the FN3 fold strands βA and βB are contributed by ABM1a and β-strands C, D, E, F and G from ABM2a. A surface exposed disulfide bond is formed between C930 and C934 of βF and βG respectively, consistent with the biochemical analyses. The anti-parallel βA and βB from ABM1a intercalate between βE and βG forming two distinct binding environments. The βB and βE form canonical anti-parallel β-strand polar interactions. Strand βA of ABM1a also forms canonical anti-parallel β-strand polar interactions with βB, but it also forms a hydrophobic zipper with the parallel βG, mainly via small aliphatic residues (Fig.6d) The FN3 structure reveals an extensive hydrophobic core, including residues targeted in this study, V689, L703, W705, Y889, Y919 and V921 (Fig. 6e), mutation of which in *P. gingivalis* disrupted the incorporation of Kgp_cat_ into the surface complex (Fig. 4).

The DUF2436 domain of ADA forms a non-canonical β-jelly-roll sandwich topology with two antiparallel β-sheets and one short α-helix, similar in architecture to the published RgpA DUF2436 structure ^18^. The Kgp DUF2436 and RgpA DUF2436 domains have^18^ an RMSD of 0.23Å based on Cα alignment using PyMOL ^32^. Two calcium ions were bound in ADA via interactions with water molecules and side-chain and backbone oxygens of several highly conserved DUF2436 residues (Fig. S3). One calcium ion was bound by the D762, E793 side chains and the N791 backbone carbonyl with D764 also in proximity. The other calcium ion was bound by D825, D852 and D853 side chains with the H765 backbone carbonyl also in proximity (Fig. 6f) The reported RgpA DUF2436 structure did not include bound calcium ions. Examination of the m*F*_o_-D*F*_c_ maps calculated from the data supplied with the RgpA DUF structure ^18^ and calculated using PDB_Redo ^33^ revealed unmodelled peaks at over 8σ that superpose onto the ADA calcium ions. Since the RgpA DUF2436 was crystallised in the absence of divalent metal ions, this suggests that calcium ions are at *bona fide* metal binding sites, presumably stabilising the loop regions.

### The solution structure of Apair confirms the novel FN3-like architecture of bound ABM1 and ABM2

Solution-state NMR was then used to determine the structure of ^13^C and ^15^N isotopically labelled Apair construct (Fig. S4). The ^15^N HSQC NMR spectrum displayed well-dispersed chemical shifts indicating folding of ABM1a and ABM2a (Fig. 7a). Interestingly, the ^15^N HSQC spectrum of the ABM2a isolated from Apair using HPLC (Fig. S1i), displayed low chemical shift dispersions (Fig S5), supporting necessary intermonomer interactions for ABM2a adopting a folded conformation.

**Figure 7.**
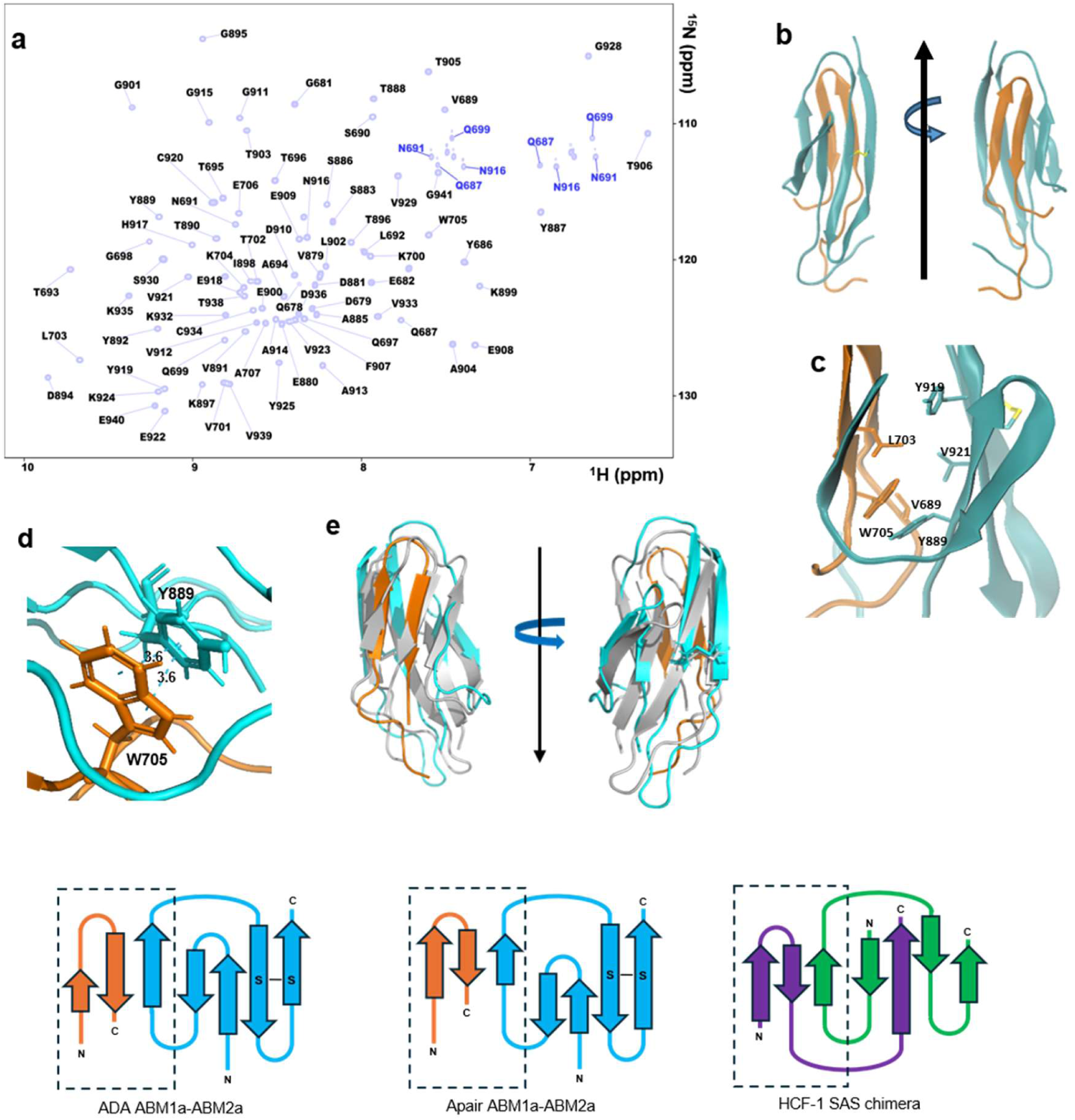
Apair forms an FN3 fold. **a.** ^15^N-^1^H HSQC NMR spectra of Apair. One letter code assignments of ABM1a and ABM2a, with side-chain asparagine and glutamine NH_2_ groups also displayed (blue). **b.** Lowest energy solution NMR structure of Apair depicting the FN3 fold formed by ABM1a (orange) and ABM2a (cyan). The disulfide bond is shown as yellow sticks. **c.** Key residues within the hydrophobic core of the Apair complex. **d.** ABM1a W705 and ABM2a Y889 showing 3.8Å equidistance between the Y889 ring centroid and the ring centroids of W705. **e.** Overlay of Apair and ADA Y686-E706 (ABM1a, orange ribbon) + Y889-V939 (ABM2a, cyan ribbon). ADA in gray ribbon. Apair ABM1a orange, and ABM2a cyan. RMSD over 913 atoms is 3.77Å. **f.** Topology model comparison of the HCF-1 Fn3 folded self-association sequence (SAS) chimera with the ADA and Apair ABM1a-ABM2a chimeras. Images were rendered using The PyMOL Molecular Graphics System, Version 3.1.6.1 Schrödinger, LLC (https://www.pymol.org/).

The Apair solution NMR structure was solved using distance and dihedral angle restraints obtained from HSQC-NOESY experiments and chemical shifts analysis. Of note, several inter ABM ^1^H-^1^H contacts were visible via through-space interactions. The lowest energy structure displayed a non-canonical FN3-like fold (Fig. 7b) with a disulfide bridge as was observed from the ADA crystal structure, but with slight variations in β-sheet structure alignments and disordered regions. This is expected due to the difference in dynamics between the solution and crystalline environments, and the absence of DUF2436 in the Apair construct. However, the ABM heterodimer of ADA and the Apair heterodimer interfaces displayed a similar hydrophobic core, which includes the critical residues inducing a decrease in activity upon mutation (Fig. 7c). In particular, the ABM1a W705 ring centroids are each 3.6 Å from the ABM2a Y889 centroid indicating strong π-π interaction (Fig 7d).

Superposition of Apair and ADA backbone Cα Y686-E706 (ABM1a) + Y889-V939 (ABM2a) showed RMSD over 913 atoms of 3.77Å (Fig. 7e). In addition to the common aliphatic residue intercalation, canonical H-bonding and π-π interactions in ADA and Apair, there are also several salt bridges. In Apair a salt bridge between K700 and E908 holds ABM1a and ABM2a together and the two β-sheets are also held by salt bridges involving ABM2a R893 and E909. Salt bridges in both ADA and Apair structures are between K897 and E900 plus E900 and K924, with Apair also having an additional salt bridge involving E922 and K932. Together, the biochemical and structural data show that non-contiguous ABM1 and ABM2 can combine to produce a highly stable, chimeric molecule with novel topology.

## DISCUSSION

In this study we focussed on the first adhesin domain of the Kgp polyprotein where ABM1a and ABM2a were chosen for mutational, biochemical, structural and *in silico* analysis. This study used *in silico* sequence alignment analysis to define the domain boundaries of the previously designated “adhesin binding motifs” of *P. gingivalis*, recognising ABM1 and an extended ABM2 in multiple proteins. Biochemical analysis of Apair indicated an intramolecular disulfide bond and robust chemical and detergent-resistant binding of the peptides that required heat for denaturation. The intramolecular-β-sheet disulfide was confirmed by both the NMR solution structure of Apair and the crystal structure of ADA (ABM1a-DUF2436-ABM2a). Each protein structure showed that the sequentially separated ABM1a and ABM2a bind to produce a hybrid module with a unique FN3-like topology.

All the *in vivo* point mutations made to Kgp herein that affected Kgp_cat_ retention on the *P. gingivalis* cell surface can be explained by perturbation of the core residues of the hybrid FN3 structure, or prevention of disulfide bonding. The gradation of *P. gingivalis* ABM mutant pigmentation observed (Fig. 4) is suggestive of a gradation in the rate of Kgp_cat_ release thus the rate of Kgp_cat_ processing of its propeptide. The V688A mutation was the least destabilising mutant, which was reflected in the mutant colony pigmentation on blood agar whereas the beige phenotype of the W705A and C920A mutants indicates that these changes had a significant destabilising effect on the Kgp complex. Analysis of FN3 β-sandwich structures deposited in the Protein Databank shows there are three regions of extreme sequence conservation. There was near absolute conservation of a tryptophan at β-strand B and this interacted with a conserved tyrosine of β-strand C ^34^, residues the equivalent of Kgp W705 and Y889. When a fusion of ABM1a-ABM2a was sent to Phyre2 ^35^ for BLAST and modelling search this Trp705 and Tyr889 residue conservation held, as did conservation with L703 and V921 (Fig. S6a). Interestingly, C920 and C934 were not conserved in this search output, suggesting the disulfide may be limited in species range. BLASTP with ABM2a as query against the RefSeq finds only *P. gingivalis*, *Porphyromonas gulae* and *Porphyromonas loveana* as hits, each of which had the Cys pairs. BLASTP search of the Clustered non-redundant database revealed similar sequences in species outside the Porphyromonadaceae, with some hits having conserved Cys, but notably the Cys are always conserved in pairs indicating potential disulfide bonding in these proteins.

The Kgp ABM1a His tag exchanges and insertions previously shown to perturb Kgp_cat_ cell surface retention ^21^ can also be explained by disruption of Kgp FN3 structure elements, except for His-tag insertion at P683 or P685 which precede ABM1a strand βA and thus do not form core residues. Interestingly, all Pro residues in the determined ABM1+ABM2 structures occur on the same end of the FN3 sandwich and the flanking ABM residues are predominantly small (Gly, Ser, Asp, Thr, Asn) (Fig 1, Fig. S6b). Proline can demarcate secondary structure elements, restrict the flexibility of an unfolded protein and push equilibrium towards the folded conformation ^36^. Thus, the proline-rich sequences that flank ABM1a and ABM2a could influence the location of β-strand boundaries and in combination with flexibility provided by small residues in domain and ABM motif linking sequences may also help drive folding. The ABM2 motifs C-terminal in *P. gingivalis* proteins do not have Cys residues and have lower sequence conservation than other ABM2 (Fig. 1). The C-termini of the gingipains and HagA contain the C-terminal signal sequence (CTD) which is recognised by the Type IX secretion system for export through the outer membrane. During export the CTD is cleaved and the C-terminus covalently attached to A-LPS by the PorU sortase ^37^. Therefore, at maturation in the extracellular environment the ABM2 motif preceding the CTD domain would be covalently ligated to ALPS and anchored into the outer membrane ^38,39^. Outer membrane anchoring would limit flexibility of the C-terminal ABM2 which may have resulted in reduced dependency on disulfide bonding and permitted sequence divergence.

RgpA, Kgp and HagA have been isolated from *P. gingivalis* in large molecular weight complexes of up to 1 MDa ^11,12^. The mechanism of formation of these large complexes remains unknown; however, based on the results of this study we propose that ABM1 and ABM2 of one polyprotein could swap with those in another protein, during or post maturation and by this means form large complexes and surface layer networks. Indeed, it has been shown that the gingipains contribute to the extensive amorphous protein network or surface coat of *P. gingivalis*, the electron dense surface layer ^38^. Although the possibility of domain swapping by a hyper-stable protein may seem contradictory, some fibronectin FN3 modules which have Tm in excess of 110°C indicating stability ^40^, unravel in response to stretching induced upon application of force, initially via β-stands A and B, the structural equivalent to ABM1 ^41,42^. In atomic force microscopy experiments Gao et al (2003) ^42^ determined that fibronectin FN3-1 βA-strand unravelling is directed by strong F-G interstrand hydrogen bonding. Further to this, the ninth and tenth fibronectin FN3 domains (FN3-9, FN3-10) act in concert to bind fibronectin to cell integrin receptors. Stretching due to cytoskeletal contraction causes tension on the bound fibronectin that can trigger unravelling of FN3-10 strands A and B exposing sites in adjacent fibrils for cross-binding and production of a stable insoluble matrix ^43^. A recombinant sub-fragment of FN3-1, anastellin ^44^, has a fold which is equivalent to that of ABM2. When added to fibronectin anastellin can trigger a polymerisation event ^44–46^. ABM2 is proposed to bind a range of host proteins including fibronectin, fibrinogen, and collagen type V because antibodies directed to the ABM2 sequence EGLATATTFEEDGVA, which is identical in the Kgp and RgpA ABM2a, protected against periodontal bone loss and inhibited binding of the RgpA-Kgp complex to these proteins ^19^. The ABM2a HPLC purified from Apair was soluble in PBS, stable in the absence of ABM1a, and the ABM2 cross strand disulfide would function to increase F-G strand stability. It would be of interest to know if under appropriate kinetic conditions ABM2a could trigger unravelling of other FN3, including other ABM1-ABM2 pairs or host proteins such as fibronectin. If the gingipain ABM1-ABM2 FN3 could dissociate upon interaction with host proteins and cross-bind it would enhance proteinase access to host proteins, potentially helping facilitate penetration of host tissues and increasing *P. gingivalis* survival and virulence.

FN3 chimera monomers are not common, although there are numerous examples of “strand swapping” between FN3 dimers, particularly in recombinant proteins ^47,48^. An example of a non-recombinant molecule with a chimeric FN3 module is host-cell factor 1 (HCF-1) a transcriptional regulator that like the gingipains undergoes proteolysis during maturation. Each of the 2 generated HCF-1 subunits has residues defined as self-association sequences (SAS) that combine to produce an FN3-fold chimera FN3-2 ^49^. But unlike the ABM1-ABM2 FN3 topology where ABM1 provides residues to only one β-sheet, each HCF-1 SAS provides residues for each FN3 β-sheet (Fig. 7). We are not aware of other FN3 that form using the ABM1-ABM2 topology.

The DUF2436 fold brings the ABM1a and ABM2a at the N-terminal and C-terminal ends of ADA into proximity, enhancing potential for the ABM hybridisation. The K1, K2 and K3 CAD structures also have proximal N- and C-termini ^14–16^ that would suitably orient flanking ABM1 and ABM2 for pairing despite the primary sequence spacing. Experimental data shows that the mature Kgp ,as well as RgpA and HagA, are proteolytically processed, which includes not only intradomain clipping but cleavage C-terminal to ABM1a and ABM1c, between K1 and K2 and N-term of K3. The evidence presented here demonstrating binding of cognate ABM1 to ABM2 provides the mechanism for retention of the processed domains as non-covalent complexes. The associated small residue linkers would provide flexible tethers giving the folded domains spatial freedom that could facilitate optimal binding to target proteins of the host or other microbiota (Fig. 8). The experimentally demonstrated strong interactions between ABM1and ABM2 reveal in the environment of the host defence and changing redox conditions during infection and tissue invasion, the kinetic stability of the disulfide-bonded ABM1-ABM2 may confer a virulence advantage by helping to maintain adhesin and proteinase targeting and function.

**Figure 8.**
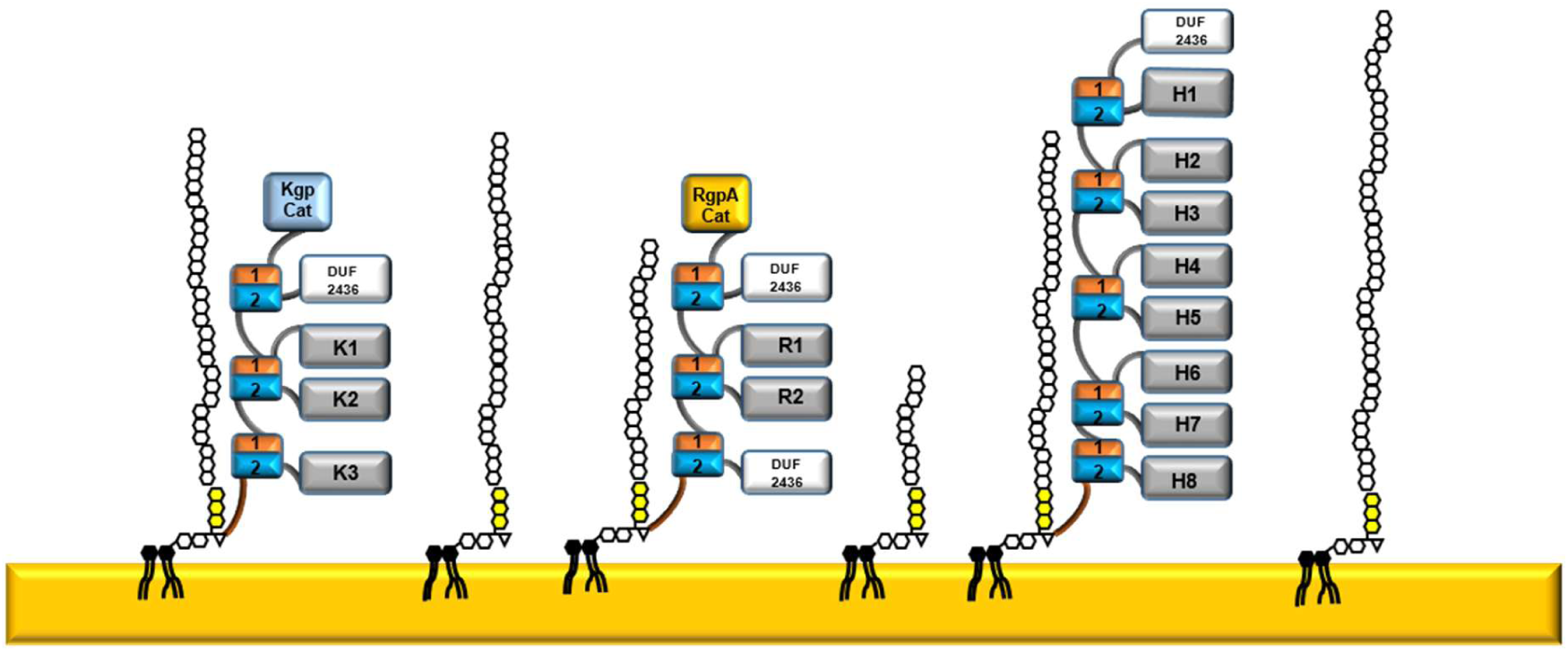
Model of protease, CAD and DUF2436 domains tethering via ABM1-ABM2 pairing. The cleavage of the polyproteins leaves each folded domain with tethered to the ABM12 backbone and would permit mobility in orientation to optimise contact with host proteins. Individual complexes anchor to the cell via anionic lipopolysaccharide modifications at the C-terminus made by the T9SS.

## Conclusion

The ABM1 and ABM2 of RgpA, Kgp and HagA, and other *P. gingivalis* proteins can bind to form FN3-like structured chimeras with a novel architecture. These ABM1 and ABM2 interactions hold the cleaved protein fragments in non-covalent complexes on the surface of *P. gingivalis*. Such interactions could explain the production of large protein complexes and surface layer networks on the surface of *P. gingivalis* and potentially point to new approaches to investigation of *P. gingivalis* and host protein interactions.

## MATERIALS AND METHODS

### *In silico* Analysis of ABM motifs

Amino acid sequence similarity searches were performed using the Basic Local Alignment Search Tool (BLAST) program from the NCBI (http://blast.ncbi.nlm.nih.gov) via BLASTP (protein-protein BLAST) and PSI-BLAST (Position-specific Iterated BLAST). ABM structure searches were conducted using and Phyre2 ^35^. Molecular figures were produced using The PyMOL Molecular Graphics System, Version 3.0 Schrödinger, LLC.

### Bacterial strains, plasmids and culture conditions

*P. gingivalis* strains were grown using Blood Agar Base agar plates (Oxoid, Basingstoke, UK) supplemented with 10% lysed horse blood or Brain Heart Infusion broth (BHI; Oxoid) supplemented with 5 µg mL^-1^ hemin and 0.5 mg mL^-1^ cysteine. Recombinant bacteria were also grown in the presence of 10 µg mL^-1^ erythromycin or 2 µg mL^-1^ ampicillin as required. *Escherichia coli* strains were grown aerobically at 37°C on Luria-Bertani (LB) agar or in LB broth supplemented with 100 µg mL^-1^ of ampicillin.

Construction of *P. gingivalis kgp* allele-exchange mutants.

Oligonucleotides used in the course of this work are listed in Table S1 and plasmids and bacteria strains produced are listed in Table S2. Allele exchange suicide plasmids (described below) were all linearised using XbaI restriction endonuclease digestion and electroporated into electroporation-competent *P. gingivalis* ^50^ with recombinants selected on HBA supplemented with 10 µg mL^-1^ erythromycin or 5 µg mL^-1^ of ampicillin.

To produce ABM1a mutants the nucleotides of *kgp* were deleted, rearranged or point mutated using essentially the same strategy outlined in ^20^. This involved a combination of splicing by overlap extension (SOE) PCR, restriction endonuclease digestion and ligation replacement of the wild-type nucleotides in the suicide plasmid vector pPC2 that contains a partial *kgp* ^20^. To illustrate, to delete the codons for 686TyrThr693 from *kgp* the primer pair ABM1del_For1: GCTTCTGCCGGTTCTTACGTAGC and YQP_ABM1_R: TTTCTGACCCTGCGTTGTAGCGGGGCTAGGCTCACCTACCTG plus primer pair YQP_ABM1_F: CAGGTAGGTGAGCCTAGCCCCGCTACAACGCAGGGTCAGAAA and ABM1del_Rev2: ACAAGAACTGGTAACCCGTATTGTCTC were used to generate two PCR amplicons using pPC2 template. These amplicons were annealed, extended and amplified using ABM1del_For1 and ABM1del_Rev2. The SOEn amplicon was digested with SnaBI and BstEII and ligated to SnaBI-BstEII digested pPC2 to generate pPC5 which was transformed into *E. col*i α-Gold cells (Bioline). After DNA sequencing confirmed that the ligated insert DNA sequence was correct pPC5 was linearised using XbaI and electroporated into ECR364 to replace *cepA*, generating *P. gingivalis* strain ECR476 (herein also called Del_N) that produces KgpΔ686-693. Correct genomic recombination was confirmed using PCR. ABM2a mutations in Kgp were made following the ABM1a mutation strategy principle but using pKgpfull which contains the entire entirety of *kgp* including the promoter, instead of pPC2 as master suicide vector. *P. gingivalis* mutant ECR669 (herein also called Kgp-neg2) that has *kgp* replaced from the *kgp* promoter after the stop codon by *cepA* was used for homologous recombination with pKgpfull-recombinant plasmids. To produce ECR669 a PCR amplicon was generated using *P. gingivalis* W50 DNA as template and primers kgp3prFor: GGAGAATCGATCTTGGACTCGGAGACTTTGT and kgp3prRev: GACTGTCTAGATGATCGGACGCCAATCGA, amplifying 300 nt 3’ to the *kgp* stop codon and incorporating a 5’ ClaI site and 3’ XbaI site. The ClaI-XbaI digested amplicon was ligated to ClaI-XbaI digested pPC1 ^20^ producing pKgpCepA containing a recombination cassette of *cepA* flanked by nt homologous to nt flanking *kgp*. Linearised pKgpCepA was electroporated into *P. gingivalis* W50 with apigmented transformants selected on HBA plates supplemented with 2 µg mL^-1^ of ampicillin. To produce pKgpfull a PCR amplicon of *P. gingivalis* W50 DNA was produced with primers ABM2_del_for: GAGACAATACGGGTTACCAG and kgp3prRev, then digested with BstEII and XbaI and ligated to BstEII-XbaI digested pPC2. The validity of the insert was confirmed by sequencing. SOE PCR (see Table S1) was used to produce DNA with ABM2a codon deletion or mutations, with amplicons containing a 5’ BstEII site and 3’ AflII site. The amplicons were BstEII-AflII digested and ligated to BstEII-AflII digested pKgpfull. Integrity of the DNA that derived from the SOEn amplicon and the correct mutation was confirmed using DNA sequencing. The recombinant plasmid was linearised with XbaI and electroporated into ECR669 with clones selected on HBA plates supplemented with erythromycin.

*P. gingivalis* cell fraction preparation.

*P. gingivalis* cells were grown in 20 mL of supplemented BHI with 7 mL of culture harvested after overnight incubation (day 1, log phase cells OD at 650 nm ∼0.6-0.8) and after 3 days of incubation (day 3, stationary phase). Cells were harvested by centrifugation at 8,000 x *g* for 10 min at 4°C. The supernatant was retained, and the cell pellet was washed twice using 7 mL of TC150 buffer (50 mM Tris-Cl, 150 mM NaCl, 5 mM CaCl2, pH 8.0). The washed cells were suspended in TC150, 700 µL for day 1 cells and or 1.4 mL for day 3 cells. An aliquot of the cells was diluted 1 in 20 in TC150 for OD at 650 nm determination. These diluted cells were used for protease activity assays. Protease inhibitor Nα-tosyl-L-lysine chloromethyl ketone hydrochloride was then added to the undiluted cells to give a concentration of 5 mM final, with incubation at 37 °C for 5 min before storing at −80 °C. These cells were used for polyacrylamide gel (PAGE) analysis and western immunoassay, essentially as previously described ^50^. The retained culture supernatants (5 mL) were subjected to ultracentrifugation at 300,000 x *g* at 4°C for 45 min and this vesicle-free supernatant (VFSN) was retained. VFSN proteins were precipitated by the addition of trichloroacetic acid to 12% (v/v) with incubation on ice for 20 min. Precipitated proteins were harvested by centrifugation at 16,000 x g for 15 min at 4°C. The pellet was washed twice with acetone and suspended in 25 mM Tris-HCl (pH 7.5) and stored at −80°C.

### Arginine and lysine-specific proteinase activity assays

*P. gingivalis* whole cells and supernatants were assessed for arginine-X-specific and lysine-X-specific proteolytic activity using *N*-α-benzoyl-_L_-Arg *p*-nitroanilide hydrochloride (BA*p*NA) and N-(p-Tosyl)-Gly-Pro-Lys 4-nitroanilide acetate salt (GPKNA) as substrates respectively. BA*p*NA and GPKNA were suspended in dimethyl sulfoxide or ethanol respectively to make 100 mM stocks. Assays were conducted at 37°C in 200 µL volumes in 96 well microtitre plates with 1 mM of substrate, TC150 buffer and 90 mM cysteine. Whole cell assays contained approximately 5 x 10^6^ (BA*p*NA assay) or 5 x 10^7^ (GPKNA assay) cells. VFSN assays had 20 µL of VFSN or 20 µL of VFSN, diluted 1 in 10 in water when required, per well. Release of 4-nitroanilide was monitored at 405 nm using a temperature controlled Victor^3^ plate reader (Perkin Elmer, Glen Waverley, Australia). Activity calculations used the extinction coefficient of 9500 M^-1^ cm^1^ ^51^.

### Protein electrophoresis and identification

Unless stated otherwise, proteins were electrophoresed under denaturing and reduced conditions using NuPAGE 10% Bis-Tris gels with NuPAGE MOPS SDS running buffer. Otherwise, they were electrophoresed using NuPAGE 4-12% Bis-Tris gradient gels with MES SDS running buffer (Invitrogen). Samples were generally prepared in NuPAGE sample buffer with 80 mM DTT reducing agent with heating to 70°C for 10 min. Gels were stained using Simply Blue Safe Stain (Invitrogen). Native PAGE was run on a 3-12% native gel (ThermoFisher Scientific) or an in-house cast gel (4% stacking and 16% resolving) at 150 volts with the samples being reduced or unreduced, heated (95 °C) or unheated before loading. The gels were stained with Coomassie blue.

### Western blot analysis

For western immunoassay whole cells lysed with Triton X-114 or VFNS TCA precipitates were mixed with NuPAGE sample buffer and loaded on a 10% NuPAGE gel with or without heating and/or DTT reducing agent before electrophoresis with NuPAGE MOPS SDS running buffer. The proteins were electro-transferred from the gels onto nitrocellulose membranes as described previously ^50^. Membranes were blocked using 5% skim milk powder in TNT buffer [25 mM Tris-HCl (pH 7.5), 500 mM NaCl, 0.1% (v/v) Triton-X100] prior to addition of primary antibodies. Polyclonal rabbit anti serum was raised to recombinant 6xHis-tagged Kgp propeptide ^20^ using the commercial Walter and Eliza Hall Institute Antibody Facility. Murine anti-RgpA sera ^52^ or anti-RgpA-Kgp-HagA proteinase adhesin complex antibodies ^22^ were obtained as previously described. Murine monoclonal antibody MAb ABM22.1C4.1G12, abbreviated here to MAb 1G12, was raised to peptide YRDGTKIKEGLTATTFEEDGVA and murine monoclonal antibody MAb ABM3.8F7.1D6, abbreviated here to MAb 1D6 was raised to peptide PNGTPNPNPNPNPNP (Kgp and RgpA ABM3 motifs), peptide antigens produced by O’Brien-Simpson *et al*., ^25^. MAb 1G12 and MAb 1D6 were developed using standard monoclonal antibody generation procedures at a commercial facility (Walter Elisa Hall Institute Antibody Facility). The immunoreactive proteins were detected by incubation for 1 h with primary antibody at the appropriate dilution in TNT buffer. The membrane was washed 3 times using TNT buffer then incubated with goat-anti rabbit or goat-anti mouse horse radish peroxidase conjugated secondary antibodies. After washing bands were detected using with SuperSignal® West Pico substrate chemiluminescence (Pierce Biotechnology, Inc., Rockford, U.S.A.) and a Las 3000 instrument (Fujifilm) for image capture.

### Production and purification of the ABM protein complex Apair and ADA

Nucleotide coding Kgp ABM1a and ABM2a with appropriate restriction enzyme sites were produce by Bioneer Pacific. The DNA were digested with BamHI and NotI or NdeI and XhoI and sequentially ligated into pETDuet-1 (Table S4) resulting in production of pApair. To produce recombinant proteins the plasmid was transformed into *E. coli* BL21(DE3) and grown in L-broth supplemented with 50 µg mL^-1^ kanamycin at 30 °C to OD600 of 0.8 then gene expression induced using 0.4 mM isopropyl β-D-1-thiogalactopyranoside (IPTG). The cells were harvested after 4 h and lysed by incubation in lysis buffer [0.2 mg mL^-1^ lysozyme, 30 µg mL^-1^ DNase I in 25 mM NaPi, 150 mM NaCl, 1% Triton X-100 and EDTA-free protease inhibitors (cOmplete ULTRA Tablets, EDTA-free, Roche), pH 7.5] for 1.5 h at 4°C with gentle agitation. The clarified lysate from centrifugation at 20,000 x g was applied to a Ni-affinity column (HisPrep FF 16/10, GE Health Care) in a phosphate binding buffer (25 mM NaPi pH 7.4, 500 mM NaCl, 10 mM imidazole, 1% Triton X-100) at 4°C. After extensive wash with phosphate buffer containing 20 mM imidazole bound proteins were eluted with a linear gradient of 20-520 mM imidazole. The absorbance at 280 nm was monitored by an *in-situ* UV detector during protein elution. Peak fractions were assessed with native and SDS-PAGE. The proteins in the best fractions were further purified and desalted with size exclusion chromatography on a HiLoad 16/60 Superdex 75 prep column (GE Healthcare). Purified proteins were identified with mass spectrometry (see below). Total protein concentration was quantified with UV-vis spectroscopy using a sum of the calculated extinction coefficients of the two protein components at 280 nm.

The recombinant plasmid coding protein ADA was produced following ligation of the synthetic DNA coding Kgp residues K676-S942 with added 5’ NcoI and 3’ XhoI restriction endonuclease sites into pET28b at digested with NcoI and XhoI. The synthetic DNA was produced and cloned by (Bioneer, Korea). Induction of the recombinant gene and subsequent N-terminal histidine-tagged ADA isolation was conducted using the same protocols used to produce Apair except for the steps (1) cell lysis being performed in ice on sonication (Cole-Parmer ultrasonic processor) for 12 min with a 35% power output and (2) anion exchange chromatography on a HiTrap Q column (Cytiva) with protein eluted at a NaCl gradient from 40 to 700 mM following the Ni-affinity purification step.

### Sedimentation equilibrium (SE) and sedimentation velocity (SV) analytical ultracentrifugation (AUC)

Both SE-AUC and SV-AUC analyses of Apair were performed on an XL-I analytical ultracentrifuge (Beckman Coulter) equipped with an AnTi-60 rotor. Apair samples (21 µM) were loaded in the sample compartment of double-sector Epon-filled centerpieces, with buffer in the reference compartment. Radial absorbance data were acquired at 20 °C. To conduct SE-AUC the Apair complex was spun at two rotor speeds of 18,000 rpm and 32,000 rpm, with radial absorbance scans acquired after equilibrium was reached at each respective speed. Scans were made using a wavelength of 285 nm and radial increments of 0.001 cm in a step scanning mode. The equilibrium distributions were fitted globally to a single species model using the program SEDPHAT ^53^. To conduct SV-AUC a rotor speed of 50,000 rpm and a wavelength of 280 nm were used, with radial increments of 0.003 cm in continuous scanning mode. The sediment boundaries were fitted to a model that describes the sedimentation of a distribution of sedimentation coefficients with no assumption of heterogeneity (c(s)) using the program ^54^. Data were fitted using a regularization parameter of p = 0.95, floating frictional ratios, and 150 sedimentation coefficient increments in the range of 0.1-20 S.

### Preparation of individual ABM1a and ABM2a

ABM1a and ABM2a were prepared by dissociation of Apair under denaturing conditions on a Shimazu HPLC system coupled with an Agilent mass spectrometer. Apair sample was loaded to an Agilent C18 HPLC prep column and eluted with a 0-100% MeOH gradient (Buffer A: 0.1% formic acid and Buffer B: 100% MeOH) monitored with mass spectrometry. Separated individual ABM1a and ABM2a of correct molar masses were pooled and freeze dried. Individually, ABM1a peptide was reconstituted in acidic conditions at pH 3.5 for solubility reasons whilst ABM2a was reconstituted in PBS buffer (25 mM sodium phosphate, 100 mM NaCl pH 7.4). The freeze-dried ABM could be reconstituted together in PBS buffer.

### Re-association of ABM1a and ABM2a to form APair*

ABM1a and ABM2a were mixed at a 1:1 molar ratio in phosphate buffer adjusted to pH 9.0 with NaOH to yield a clear solution and incubated at 4°C for 2 h. Apair* was then resolved on a Superdex 75 10/300 column in the PBS buffer.

### Denaturation induced dissociation of APair

For denaturation Apair was heated at 95°C for 10 min or incubated with denaturants (8 M urea or 0.5% SDS) in PBS (25 mM sodium phosphate, 100 mM NaCl pH 7.4) at room temperature, in air, for 30 min. For denaturation under reducing conditions, 100 mM DTT was included with the denaturants and later reduced by dialysis against 3 mM DTT in the denaturation solution buffer to meet the requirement for DTT concentration to be ≤5 mM for Ni-affinity chromatography. The dialysed solution was loaded on a Ni-affinity spin column (HisPur Ni-NTA Spin Column, ThermoFisher Scientific) and the bound proteins were eluted with imidazole at appropriate concentrations.

### Mass spectrometry

Purified Apair and its component peptides were analysed with LC-MS using the method previously described ^55^. MS data were collected on an Agilent 6520 Accurate-mass TOF LC-MS system (USA) in positive ionization mode coupled with an Agilent 1200 HPLC system (Germany). Mass spectra were deconvoluted with Agilent MassHunter qualitative analysis software. MS data of ADA were acquired on a Waters Synapt XS IMS Q TOF mass spectrometer and processed with MassLynx software. The mass spectrometry data have been deposited to the ProteomeXchange Consortium via the PRIDE ^56^ partner repository with the dataset identifier PXD087706 and 10.6019/PXD087706.

### Analytical size exclusion chromatography (SEC)

Gel filtration analysis of ADA was performed at room temperature using an analytical Superdex 75 column and an AKTA FPLC chromatographic system (GE Healthcare) in PBS buffer. The column was calibrated with the protein standards from a LMW gel filtration calibration kit (GE Healthcare). Protein molar masses were determined against a calibration curve as per the manufacturer’s instructions.

### Thiol Assay

Free thiols were determined using Ellman’s reagent in 0.1 M NaPi, pH 8.0 under non-denaturing or 6 M guanidinium chloride denaturing conditions with DTT and GSH as controls ^57,58^.

### NMR Spectroscopy

Isotope labelling of Apair with C-13 and N-15 was performed as previously reported with minor modifications ^59^. *E. coli* cells were initially grown at 37 °C in M9 minimal medium salt solution supplemented with carbon source ^12^C-glucose, (2.0 g L^-1^) and nitrogen source ^14^NH4Cl (2 g L^-1^) supplemented with 50 µg mL^-1^ kanamycin until OD600 of around 1.0. The cells were harvested by centrifugation at 5,000 g at 16 °C followed by washing twice with the M9 salt solution. Cell pellets were then resuspended and transferred into fresh medium supplemented with carbon-13 (^13^C-glucose, 2 g L^-1^ culture) and nitrogen-15 (^15^NH4Cl, 2 g L^-1^ culture). The cells were grown for 1 h with shaking at 16 °C before addition of 0.4 mM IPTG. After growing for a further 20 h the cells were harvested and lysed by sonication. Isotopically labelled Apair was purified following the same procedure used for unlabelled Apair. Isotopic incorporation rate was assessed by LC-MS to be 98.3% for ABM1a and 97.5% for ABM2a (Table S5 and Fig. S4).

NMR experiments were performed on U-[^15^N,^13^C] Apair resuspended in a phosphate buffer (50 mM phosphate pH 7, 0.1 mM DSS, 10% D2O) at 298 K on a 700 MHz NEO Bruker spectrometer equipped with 5 mm ^1^H,^15^N cryo-enhanced probe. For chemical shift assignment, ^15^N HSQC and ^13^C ct-HSQC, ^15^N HSQC-TOCSY (60 ms mixing time, NUS 25%), ^15^N HSQC-NOESY (100 ms mixing time), HNCACB (NUS 26%), HNHAHB (NUS 30%), HNCO (NUS 20%), HN(CA)CO (NUS 20%), HNCA(NUS 32%) and HN(CO)CA (NUS 32%) were performed, with NUS points acquired at >= 3pts per expected signal. Data were processed within TopSpin v4.4 (Bruker, Billerica, MA, USA) and analysed using CCPNmr v3.2 ^60^. For structure determination, ^15^N HSQC-NOESY (100 ms mixing time) and ^13^C HSQC-NOESY (100 ms mixing time) were used for intra- and inter-molecular distance restraints. Dihedral angles were obtained via HNHA ^3^J coupling measurements, and prediction from Talos-N ^61^with ^15^N, ^13^Cα, ^13^Cβ, ^13^CO, ^1^Hα and HN chemical shifts as inputs. Structure calculations were performed using a standard simulated-annealing protocol in Xplor-NIH v3.11.1 ^62^, using charged histidines and a disulfide bond between residue Cys^44^ and Cys^58^. MolProbity ^63^ was used to validate the 10 lowest energy structure ensembles.

^15^N backbone R1 and R2 relaxation measurements were recorded at 700 MHz and 298K and with a recycle delay of 3s using temperature compensated train of pulses before acquisition. For relaxation rate (R1) and transverse relaxation rate (R2) measurements the longitudinal R1 relaxation value was determined from series of 14 relaxation delays including 20, 60 (repeated 3 times), 200, 400, 600 (repeated 3 times), 800, 1200 (repeated 3 times) and 2000 ms with a repetition of delays corresponding to 10 ms. The transverse relaxation rate R2 was measured using 12 Carr-Purcell-Meiboom-Gill (CPMG) delays of 15.68, 31.36 (repeated twice), 62.70 (repeated twice), 125.44 (repeated twice), 156.80, 188.16 (repeated twice), 219.52 and 250.88 ms with a repetition of delays set at 15.68 ms. The peak integrals were obtained via the dynamic module in CCPNmr v3.2 and fitted to a single exponential decay, with fit uncertainty (covariance) used as standard deviation (see SI).

### **X-**ray crystallography

Commercial crystallisation screens using an NT8v4-Drop Setter crystallisation robot (Formulatrix, USA) in MRC 96-Well Triple Drop Plates (Molecular Dimensions, UK) were used to identify suitable conditions for crystal growth. Sitting drops containing 0.1 μL protein and 0.1 μL reservoir solution were incubated at 4° or 20° and imaged under visible and UV light using a RockImager 1000 (Formulatrix, USA).

ADA was screened against MCSG I-IV crystallisation screens. Crystals grew as small plates measuring approximately 70 X 23 X 10 µm at 20°C with a reservoir solution composed of 32% polyethylene glycol monomethyl ether 550, 100 mM Tris pH 6.8, 50 mM CaCl2. Crystals were flash cooled by plunging them directly into liquid nitrogen.

All diffraction data were collected from a single crystal at the Australian Synchrotron on the beamlines MX3 at a wavelength of 0.95372 Å and a temperature of 100 K. Cell refinement and data reduction were carried out with XDS ^64^, CCTBX ^65^and CCP4 ^66^ interfaced through FastDP ^67^.

Phase information was generated by the molecular replacement method using PHASER ^68^ using DUF2436 (PDB ID 9ISP) ^18^ as the search model. One copy of ADA was found in the asymmetric unit with a log-likelihood gain of 896 and a TFZ score of 30. Model building was carried out manually using COOT ^69^ and refinement was carried out using PHENIX.refine ^70^. Anomalous difference Fourier maps were used to locate the two calcium ions.

## ACKNOWLEDGEMENTS

We acknowledge use of equipment in the following platforms located at Bio21 Institute: Melbourne Magnetic Resonance, Mass Spectrometry and Proteomics Facility, and Melbourne Protein Characterisation which includes the Bio21-WEHI Crystallisation Facility. We thank the staff of these platforms for their assistance. Some of this research was conducted at the MX3 beamline of the Australian Synchrotron, part of the Australian Nuclear Science and Technology Organisation.

## DATA AVAILABILITY

Data for this manuscript is presented in text or supplemental materials with raw images used to produce figure panels shown in the Source data file. ADA X-ray crystallography data is available in PDB under PDB_00009Y39. The raw NMR data, chemical shift assignments, distance restraints and dihedral angle restraints are deposited under BMRB code 36890. The solution NMR structures are deposited in the Protein Data Bank under accession number PDB ID pdb_000048LE, BMRB ID 36890. Mass spectrometry data for Apair and ADA are available via ProteomeXchange with identifier PXD087706.

## AUTHOR CONTRIBUTIONS

CAS wrote the main manuscript text; all authors reviewed the manuscript. All authors contributed to experimental design, execution and interpretation as appropriate. CAS, PDV and NS supervised JEH. CAS and NS were supervisors of SMC and YT. ECR provided overall project direction and funding. MWP oversaw crystal structure studies and is a supervisor of MAG.

